# Temperature-dependent growth of diverse *Legionella* species

**DOI:** 10.64898/2026.11.27.769833

**Authors:** Marianne Grimard-Conea, Frederik Hammes

**Affiliations:** Department of Environmental Microbiology, Eawag, Swiss Federal Institute of Aquatic Science and Technology, Dübendorf, Switzerland

**Keywords:** *Legionella*, temperature, growth kinetics, building plumbing, drinking water

## Abstract

Temperature is a primary control parameter for *Legionella* in building plumbing systems, yet quantitative growth data remain largely centered on *L. pneumophila* and limited temperature ranges. This study compared temperature-dependent growth dynamics of 18 clinically relevant *Legionella* strains (15 species and four *L. pneumophila* strains) between 16 and 50°C through standardized batch growth assays generating growth curves from optical density (OD_600_) measurements. Results showed that temperature did not exert a uniform pressure across strains. No strain grew at 16°C, whereas 11 of 18 strains grew at 20°C. Strain-specific growth optima occurred at 30, 35, 40, or 45°C, and growth ranges varied from 12°C (18 - 30°C) for *L. anisa* to 30° C (20 - 50°C) for *L. pneumophila* serogroup (sg) 6. The number of growing strains declined sharply above 43 °C, while growth at 48 - 50°C was restricted to only *L. londiniensis* and two *L. pneumophila* strains, although with marked replicate variability. Temperature also affected growth metrics, with maximum specific growth rates increasing and lag phases decreasing, both near-linearly toward strain-specific optima. Regardless of temperatures, *L. pneumophila* generally reached significantly higher cell densities than non-*pneumophila* species, likely indicating a strong medium bias. This dataset highlights the importance of considering *Legionella* diversity in ecological and applied studies, and supports more species- and strain-resolved predictive modelling for risk assessment and thermal control in building plumbing systems.

**Importance:** *Legionella* bacteria are waterborne opportunistic pathogens that colonize engineered water systems and cause Legionnaires’ disease. Temperature is a key factor shaping their growth, yet knowledge remains fragmented, with few standardized quantitative datasets spanning multiple clinically relevant species and broad temperature ranges relevant to building plumbing. This limits the ability to predict how temperature regimes shape *Legionella* growth, persistence, competition, and co-occurrence in these systems. Comparative growth metrics across diverse species and strains can therefore support models that account for *Legionella* diversity and temperature-related dominance patterns in engineered water systems.

## Introduction

*Legionella* spp. are bacteria of considerable health concern because they cause severe respiratory disease and can colonize both natural environments and engineered water systems. Exposure to *Legionella* spp. primarily occurs through inhalation of contaminated aerosols, which can lead to Legionnaires’ disease (pneumonia) or Pontiac fever (milder fever-like illness) (Fields et al., 2002). Notification rates of Legionnaires’ disease have increased worldwide in recent decades, reaching their highest reported incidence in the European Union and European Economic Area at 3.2 cases per 100,000 population (ECDC, 2026), and recently exceeding 6 cases per 100,000 population in Switzerland (Hammes et al., 2025). Although *Legionella pneumophila* accounts for the vast majority of the public health burden, the genus encompasses a broad environmental diversity, including a growing number of clinically relevant non-*pneumophila* species identified in both environmental and clinical investigations such as *L. longbeachae*, *L. bozemanii*, *L. micdadei*, *L. anisa*, *L. maceachernii*, and *L. dumoffii* (Beauté et al., 2020; ECDC, 2026).

Temperature is widely recognized as a key factor shaping the occurrence and growth of *Legionella* (NASEM, 2020). Early ecological investigations showed that *L. pneumophila* can be isolated from aquatic environments spanning from 5.7 to 63°C, with higher recovery frequencies at 36 - 70°C, thus demonstrating its broad thermal distribution in the environment (Fliermans et al., 1981). Two complementary studies (Yee and Wadowsky, 1982; Wadowsky et al., 1985) showed that naturally occurring *L. pneumophila* in tap water multiplied primarily under warm conditions, with growth observed at 32 - 42°C, little or no multiplication at 25°C, and colony-forming unit (CFU) counts declining rapidly above 42°C. Notably, the greatest increases in culturable *L. pneumophila* concentrations were observed at 37 - 42°C. Together, these studies established the basis for describing *L. pneumophila* as a mesophilic bacterium.

Growth assays in model systems and laboratory media, although largely focused on *L. pneumophila*, later provided informative evidence that these temperature dependencies also vary among the few *Legionella* species tested to date, with strain-level differences within species, even within serogroups (sg), and especially near growth limits. For example, in a model potable water system containing complex microbiota, *L. pneumophila* was most abundant in biofilms formed on plastic surfaces at 40°C, survived at 50°C, and was not detected at 60°C (Rogers et al., 1994). Using a temperature-gradient incubator, Konishi and colleagues (2006) showed that three *L. pneumophila* sg 1 strains did not multiply above 44°C in broth and on agar, despite longest cell elongation measured near-below this threshold. In contrast, broader genotype (gt)-level comparisons by Sharaby and colleagues (2017) showed temperature-dependent growth variation in *L. pneumophila* cultured in rich media between 25 and 42°C. For example, gt 4 had higher growth rates at 25 - 30°C, whereas gt 15 reached higher cell densities at 42°C, and was the only gt still growing at 45°C. Across all genotypes, the shortest lag phase was observed at 42° C with 2.1 h, compared with nearly 17 h at 25°C. Moreover, Hochstrasser and Hilbi (2022) demonstrated optimal growth of different *L. pneumophila* strains around 40°C, with similar doubling times near these optima despite distinct lag phases, except for one sg 1 strain which peaked at 45°C. By comparison, *L. longbeachae* and *L. micdadei* had more restricted or slower growth and lower final cell densities than *L. pneumophila*. Veenendaal and colleagues (2017) likewise found species-specific differences in recovery on agar near upper temperature limits. *L. anisa*, *L. dumoffii*, and *L. gormanii* were strongly reduced or absent at 40 - 42°C, whereas *L. jordanis* and *L. pneumophila* maintained high relative recovery at 42°C. Finally, another study measured CO_2_ production (i.e., respiration) up to 51.6°C in liquid media cultures of four clinical and environmental *L. pneumophila* isolates, although cell multiplication generally ceased between 48 and 50°C (Kusnetsov et al., 1996).

Overall, current knowledge of temperature-dependent growth of *Legionella* spp. remains fragmented, with a shortage of standardizedquantitative datasets spanning multiple clinically relevant species and broad temperature ranges relevant to building plumbing systems (Ortiz et al., 2026). This limits the ability to predict how temperature regimes shape *Legionella* growth, selection, co-occurrence and persistence in building water systems. Therefore, the objective of this study was to quantify the temperature-dependent growth of multiple clinically relevant *Legionella* strains (15 species, including four *L. pneumophila* strains) across a broad temperature range (16 - 50°C), with estimation of growth parameters such as maximum specific growth rates, lag phases, doubling times, carrying capacities and growth ranges and optima.

## Results

### Growth ranges and temperature optima

The temperature ranges within which growth was detected (△T), and temperature optima (temperature with the highest µ_max_) differed markedly among *Legionella* strains (**Fig. 1**). No strain had measurable growth at 16°C, even after 14 days of incubation, whereas 11 of 18 strains grew at 20°C, indicating a clear transition in growth capability between these temperatures. Growth above 40°C was also restricted to a subset of strains, with all four *L. pneumophila* strains, *L. jordanis*, *L. micdadei* and *L. londiniensis* reaching at least 43°C, while only *L. pneumophila* sg 1 (I), *L. pneumophila* sg 6, and *L. londiniensis* grew at 48 - 50°C. Notably, the four *L. pneumophila* strains differed in their upper growth limits, with sg 1 (II) and sg 8 growing only up to 43°C, compared with 48°C for sg 1 (I) and 50°C for sg 6. However, growth at 48 - 50°C was not reproducible across all six replicates for the three strains tested, being more consistent for *L. londiniensis* (6/6 replicates at 48°C and 4/6 at 50°C) and more sporadic for the two *L. pneumophila* strains (sg 1: 2/6 and 0/6; sg 6: 4/6 and 2/6 at 48 and 50°C, respectively). Temperature optima were predominantly located between 35 and 40°C, with higher optima at 43 - 45°C recorded only for *L. micdadei*, *L. londiniensis*, and two *L. pneumophila* strains. *L. londiniensis* showed the highest optimum (48°C) and *L. anisa* had the lowest (30°C).

**Fig. 1.**
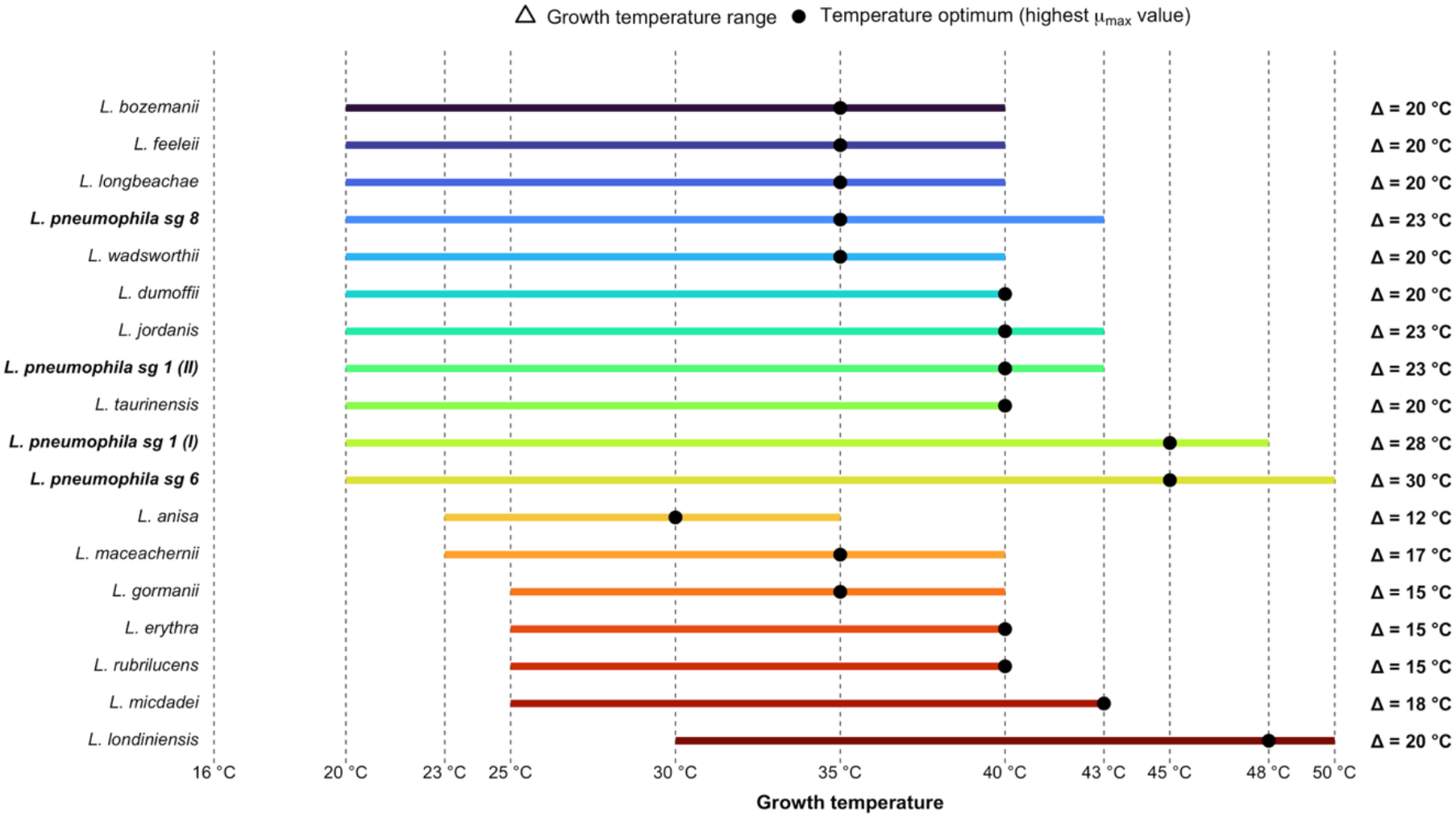
Growth temperature ranges (△T) and temperature optima (•) of different *Legionella* strains in BYE broth after prior cultivation at 37°C. Growth temperature ranges indicate the intervals within which growth was detected, while the temperature optimum is defined as the temperature at which the highest maximum specific growth rate was measured, based on three replicates per strain at 16 - 45°C and six replicates per strain at 48 - 50°C. Vertical gridlines indicate temperatures at which experiments were done.

The narrowest temperature ranges were observed for *L. anisa* (△T = 12°C), followed by *L. gormanii*, *L. erythra*, and *L. rubrilucens* (△T = 15°C), while the broadest ranges were observed for *L. pneumophila* sg 1 (I) (△T = 28°C) and *L. pneumophila* sg 6 (△T = 30°C). Strains with the narrower ranges generally grew within the central portion (23 - 40°C) of the tested growth temperatures. Interestingly, *L. londiniensis* showed a growth range shifted toward higher temperatures 30 - 50°C.

### Temperature-dependent growth metrics

Notable differences in strain-specific growth kinetics were measured across *Legionella* strains, including among *L. pneumophila* strains and even between the two sg 1 strains. These metrics included the lag phase (time required to initiate detectable growth), the maximum specific growth rate (µ_max_) and doubling time (maximum rate of increase during exponential growth), and carrying capacity (maximum OD_600_ reached). **Fig. 2** shows as an example the OD_600_ measurements for different strains at 35°C. Across temperatures, standard deviation among replicates was generally low during early growth but became more apparent after cultures reached stationary phase.

**Fig. 2.**
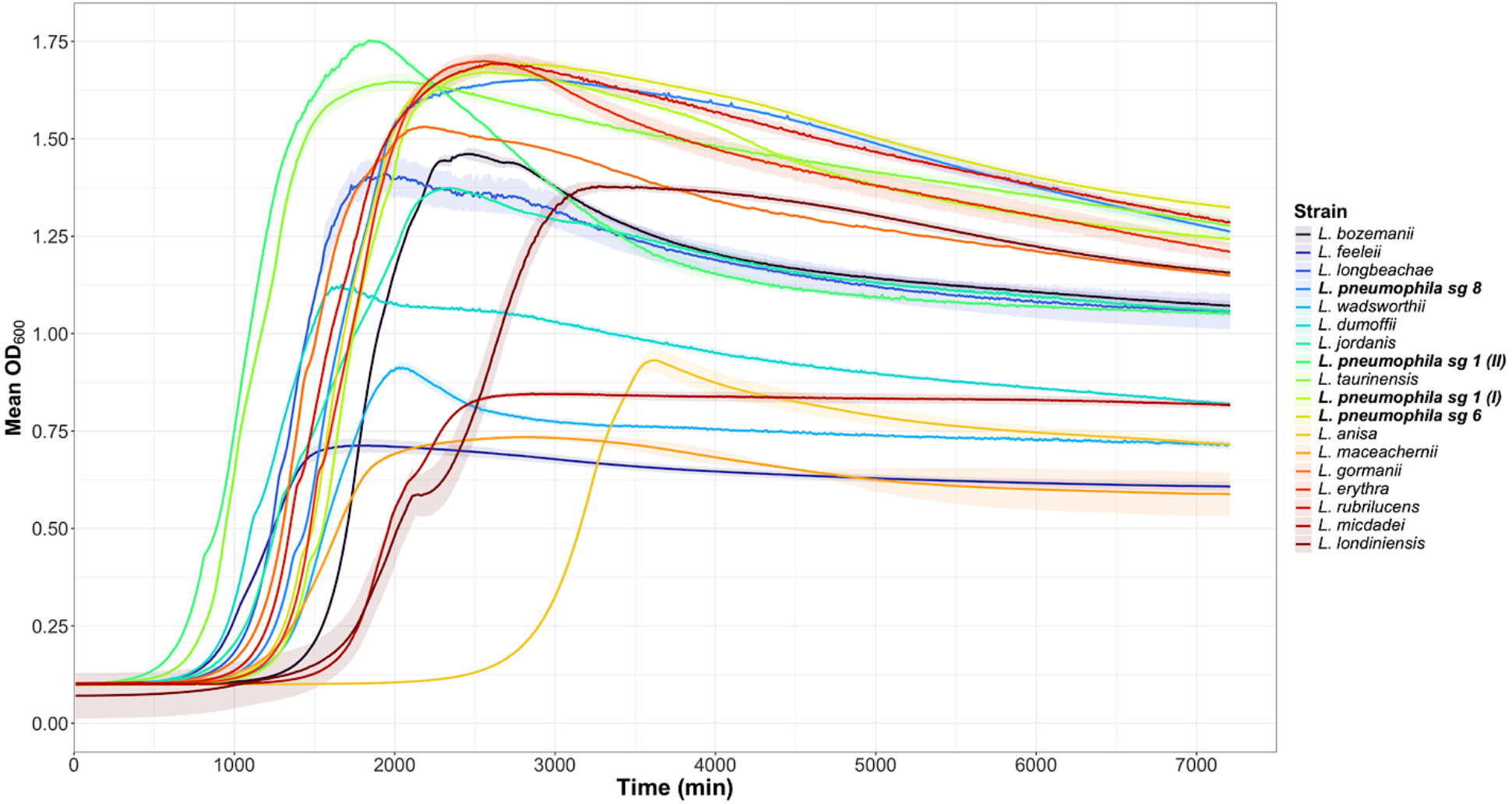
Optical density (OD_600_) of different *Legionella* strains growing at 35°C in BYE broth after prior cultivation at 37°C. OD_600_ was measured every 10 min over five days, with each color representing one strain. Lines show mean OD_600_ values over time, and shaded bands indicate standard deviation from triplicate samples.

*Lag phase*. Generally, lag phases shortened near-linearly between 20 and 35°C (R^2^ = 0.94), from an average of 120 h at 20°C to 24 h at 35°C (**Fig. 3**A). The broadest distribution of values occurred at low temperatures, particularly at 20°C where they extended from 74 h for *L. longbeachae* to 164 h for *L. pneumophila* sg 1 (I). Lag phases were more closely distributed between 35 - 40°C, with most strains clustering between 15 and 30 h. At its temperature optimum, *L. anisa* had a markedly longer lag phase (60 h at 30°C) than the other strains at their respective optima (11 - 30 h). For the three strains growing at high temperatures (> 45°C), lag phases increased from 18-22 h at 40°C to 35 - 60 h at 50°C, hence following a bowl-shaped temperature response (**Fig. 3**).

**Fig. 3.**
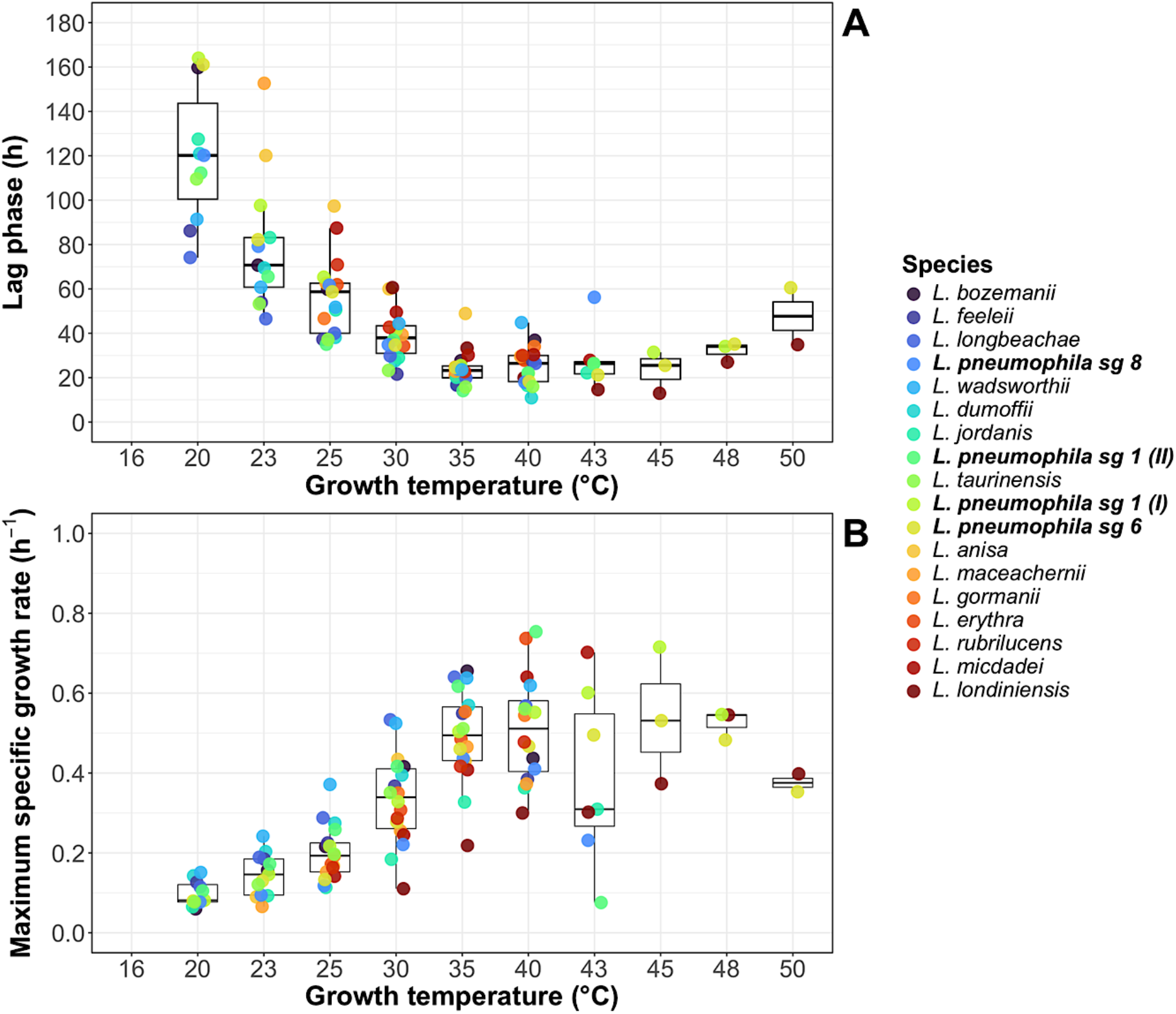
Lag phase (h) (**A**) and maximum specific growth rate, µ_max_ (h^-1^) (**B**) of different *Legionella* strains growing in BYE broth after prior cultivation at 37°C. Legend: Horizontal bar - Median, Boxes - 25^th^ and 75^th^ percentiles, Data points - Mean value of replicate cultures (n = 3) for each strain with measurable growth.

*Maximum specific growth rate (µ_max_).* Mean µ_max_ values increased near-linearly from 20 to 40°C (R^2^ = 0.98), except for *L. pneumophila* sg 1 (I) and *L. londiniensis* which remarkably peaked at 45° C and 48°C, respectively (**Fig. 3**B). Within this same temperature range, *L. dumoffii* was among the fastest-growing strains (0.14 - 1.11 h^-1^), whereas *L. jordanis* was consistently among the slowest ones (0.07 - 0.36 h^-1^). Notably, *L. anisa* had relatively low µ_max_ values at 23°C (0.09 h^-1^) compared to the other strains, but among the highest values at 30°C (0.43 h^-1^), its temperature optimum. In contrast, *L. londiniensis* remained among the slower-growing strains up to 40°C and shifted among the highest µ_max_ values at higher temperatures (> 45°C). Overall, µ_max_ values were more tightly distributed at lower temperatures, particularly below 23°C, while their spread increased with temperature as strain-specific differences became more apparent. A broad distribution was especially visible at 43°C, where high-temperature growing strains continued to show increasing µ_max_ values with increasing temperature, whereas others were beyond their respective temperature optimum and showed reduced growth rates near their upper temperature growth range.

*Doubling time*. Doubling times, derived from µ_max_ values through a non-linear relationship, reflected broadly similar trends (**Fig. S1**) while providing a complementary interpretation of growth dynamics. Although µ_max_ values differed only slightly among strains at low temperatures (< 25°C), their corresponding doubling times spanned a wide range. For example, doubling times ranged from 4.6 h (*L. wadsworthii*) to almost 12 h (*L. bozemanii*) at 20°C. At higher µ_max_, and thus at higher temperatures, doubling times became more tightly clustered, mostly ranging 1 - 3 h from 35°C onward.

*Carrying capacity*. Unlike the previous growth metrics, carrying capacity showed no clear temperature-dependent pattern (data not shown) and was more likely a function of the BYE broth composition and how different *Legionella* species used the available nutrients. All four *L. pneumophila* strains generally had significantly higher values than non-*pneumophila* species (p < 0.05). In fact, these carrying capacities were approximatively 1.2 - 1.5-fold greater, indicating higher maximum biomass accumulation under the tested conditions. In contrast, the lowest carrying capacities were typically observed for *L. anisa*, *L. feeleii*, *L. jordanis*, and *L. londiniensis* between 16 and 50°C.

### Influence of prior cultivation temperature

At the individual strain level, Kruskal-Wallis tests pooling data across growth temperatures (16 - 50°C) showed no significant differences between prior cultivation at 30 and 37°C for any growth metric, indicating no clear species- or strain-specific effect of prior cultivation temperature (**Table S1**). However, when strains were pooled and comparisons were made at growth temperature-level, lag phase appeared more sensitive to prior cultivation conditions. Median lag phases were significantly shorter at growth temperatures of 30°C (p = 0.01), 35°C (p = 0.05), and 40°C (p = 0.01) following prior cultivation at 30°C rather than 37°C, indicating earlier growth onset under these conditions (**Table S2**).

### Thermal sensitivity ranking

In this study, thermal sensitivity was calculated as the rate of change in strain-specific relative growth rate (%/° C), defined as the linear regression slope fitted between the lowest temperature supporting growth and the temperature at which µ_max_ was reached (temperature optimum). Therefore, this slope describes the temperature-dependant change in growth rate, relative to the optimum value (µ_max_) (**Fig. 4**). More specifically, lower slope values indicate strains for which µ_max_ changed more gradually with temperature before reaching the optimum, while higher values indicate a greater sensitivity to temperature changes. Overall, thermal sensitivities varied among the different *Legionella* strains, with slopes ranging from 3 to 7 %/° C, and were fairly consistent with growth temperature ranges. More specifically, the least sensitive strains included *L. pneumophila* sg 1 (I) (s = 3.4 %/° C), *L. pneumophila* sg 6 (s = 3.6 %/° C), and *L. londiniensis* (s = 3.0 %/° C), which also generally grew across wider temperature ranges (**Fig. 1**). In contrast, *L. anisa* showed the highest thermal sensitivity (s = 7.3 %/° C) and the narrowest growth range, followed by *L. gormanii* (s = 5.7 %/° C) and *L. longbeachae* (s = 5.6 %/° C).

**Fig. 4.**
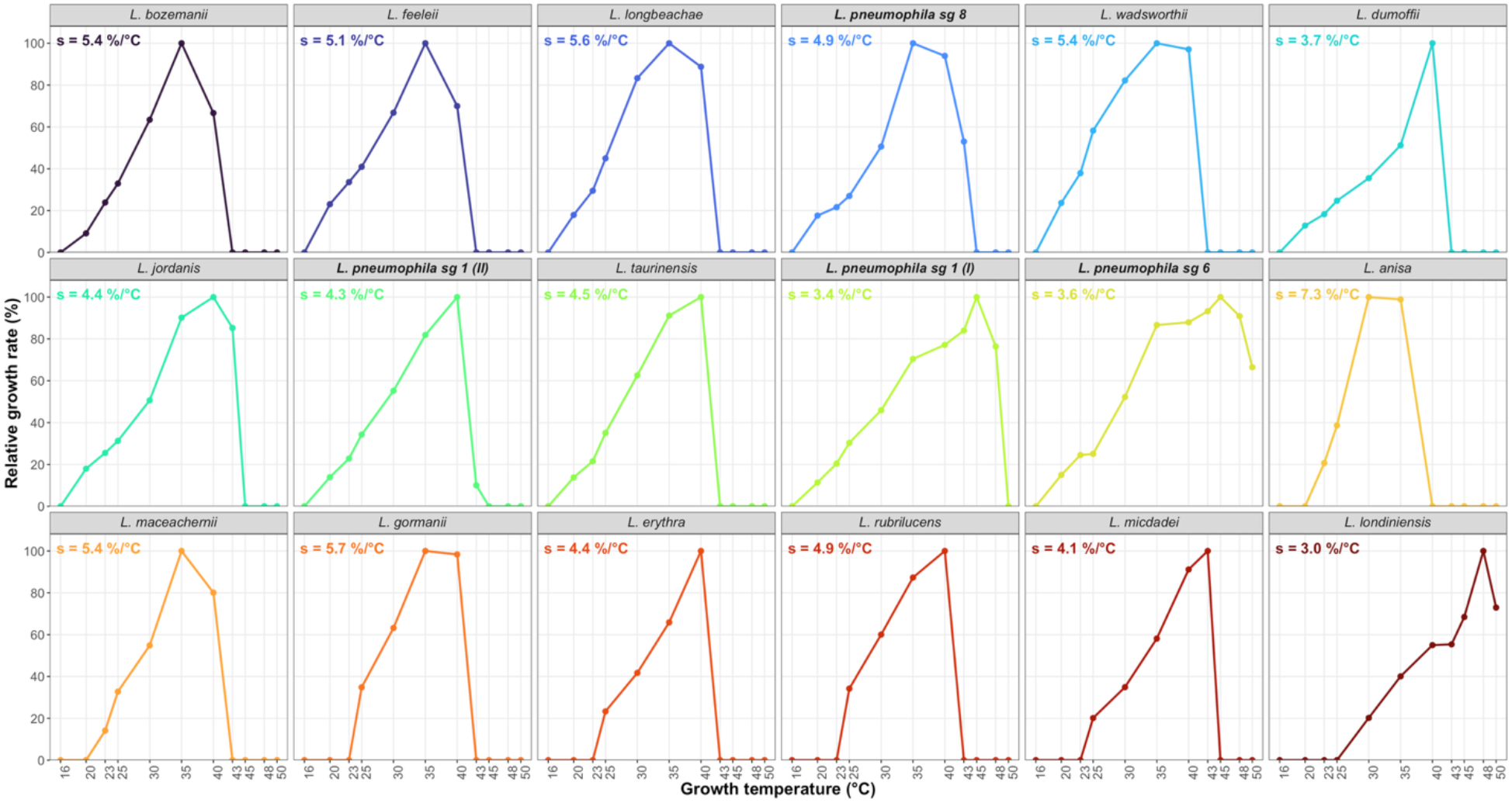
Relative growth rate (% relative to highest µ_max_ value) of different *Legionella* strains in BYE broth after prior cultivation at 37°C from 16 to 50°C. Legend: s - Slope value (%/° C) defined as the observed thermal sensitivity and calculated from the lowest temperature supporting growth to the temperature optimum of each strain using linear regressions (R^2^ = 0.86 - 0.99), Data points - Mean relative maximum specific growth at each growth temperature and calculated from replicate cultures (n = 3), Vertical lines - Temperatures at which growth experiments were done.

Differences in the ability of some *Legionella* strains to maintain high relative growth rate across temperatures near their optima were also observed (**Fig. 4**). For example, *L. pneumophila* sg 6 and *L. pneumophila* sg 1 (I) both maintained high relative growth rate (> 70% of optimum) near their temperature optima over a wide range of temperatures (35 to 48°C), indicating a broad interval of near-optimal growth. Species such as *L. pneumophila* sg 8, *L. dumoffii*, *L. maceachernii*, and *L. anisa* instead showed a large increase in relative growth rate (> 40 - 60 %) within a 5°C interval preceding their temperature optimum. Additionally, several strains (e.g., *L. micdadei* and *L. taurinensis*) had sharp declines in their relative growth rate, within only 2 to 3°C after their optimum, suggesting that their optima were close to their upper growth limits.

## Discussion

Our results showed that a single thermal profile does not adequately represent the tested set of 18 clinically relevant *Legionella* strains, with considerable differences observed across species and even within *L. pneumophila* serogroups. Growth ranges and optima (**Fig. 1**), and growth metrics (**Fig. 3**) differed markedly among species and across temperatures.

### Thermal growth dynamics differ across the *Legionella* genus and within-species

#### Differences in growth ranges and optima likely underestimates genus-wide diversity

The transition from no growth at 16°C to growth by more than half of the strains at 20°C shows a lower boundary for this panel of clinical *Legionella* strains (**Fig. 1**). Similarly, at the upper end, growth above 45°C was observed in only four strains, suggesting strain-specific mechanisms supporting high temperature growth. However, these clinical *Legionella* strains were isolated under standard cultivation conditions and are unlikely to represent the full width of temperature responses across the genus. Such biases associated with isolation methods and isolate origin were demonstrated by Sharaby and colleagues (2017), who showed that clinical *L. pneumophila* isolates grew faster than environmental isolates at 37 and 42°C, whereas environmental lineages had more genotype-specific temperature preferences, with some growing faster at lower temperatures (< 30°C) or at higher temperatures (> 42°C).

The temperature boundaries we observed are broadly consistent with previous experimental and environmental studies, although available data are strongly focused on *L. pneumophila*. Growth of *L. pneumophila* in tap water has been reported from 25 to 42°C, with low temperatures mainly delaying or limiting multiplication (Yee and Wadowsky, 1982; Wadowsky et al., 1985). In contrast, non-*pneumophila* species have been cultured from tap water at 21 - 31°C (Pryor et al., 2004), and reported in drinking water even at temperatures below 15°C (Wullings and van der Kooij, 2006). Above 42°C, several studies reported limited growth for *L. pneumophila* and a few non-*pneumophila* species in nutrient-rich liquid media (Kusnetsov et al., 1996; Sharaby et al., 2017; Hochstrasser et Hilbi, 2022) or on agar (Konishi et al., 2006; Veenendaal et al., 2017). Most striking from our study was the observation of growth at 48 - 50°C by two *L. pneumophila* strains and *L. londiniensis*, exceeding previously reported upper growth limits around 45°C for *L. pneumophila* (Sharaby et al., 2017; Hochstrasser et Hilbi, 2022). The high temperature growth of *L. londiniensis* is also consistent with its frequent isolation from hot spring waters in Japan (Furuhata et al., 2010) and Tunisia (Ghrairi et al., 2013). Interestingly, these upper growth limits may even increase through selection of heat-resistant populations, as supported by adaptive laboratory evolution of *L. pneumophila* showing increased survival up to 59°C after repeated heat shocks (Liang et al., 2023).

The full thermal diversity of the genus is likely considerably wider, and future isolation of environmental strains is expected to substantially expand its known growth temperature ranges, especially given the unexplored diversity of the *Legionellaceae* family (Gabrielli et al., 2024). For example, the recent isolation of *L. antarctica* from Antarctic lake sediments highlights how extreme and previously uncharted environments can expand the known growth ranges of the genus, with this particular species rather growing from 4 to 25°C (Shimada et al., 2021). However, species adapted to such colder environments may have limited clinical relevance if they are unable to grow near human body temperatures.

#### Differences in growth metrics may shape dominance patterns

Several studies have shown co-occurrence and habitat-specific dominance of multiple *Legionella* species in the same environment. For example, *L. pneumophila* co-occurred with 5-14 other *Legionella* phylotypes in hot drinking water, consistently accounting for 8-40% of the *Legionella* community, while cold water had a distinct *Legionella* community composition (Lesnik et al., 2016). In a single cooling tower monitored over two years, 85 *Legionella* phylotypes were detected, with *L. pneumophila* being the most abundant identified species and changes in species dominance associated with seasonal temperature shifts (Pereira et al., 2017). Strain-level differences in growth rates and lag phases across temperatures (**Fig. 3**) suggest that temperature can confer growth advantages that contribute to these dominance patterns, by affecting how quickly different species can initiate and sustain competitive growth under specific thermal conditions. The broad growth temperature ranges, short lag phases, and high growth rates observed for most *L. pneumophila* strains in our study may further support the species’ widespread occurrence and predominance in warm water systems, for example accounting for 84% of *Legionella*-positive samples in a large survey of more than 10’000 systems (Dilger et al., 2018). The relative prevalence of co-occuring species can also vary with temperature, as *L. anisa* was more frequently isolated from cold than hot water samples in a hospital water system (De Giglio et al., 2023).

However, growth assays in this study were performed as pure cultures at fixed temperatures in nutrient-rich medium. Although this approach is commonly used to compare temperature-dependent growth responses of *Legionella* spp. (Sharaby et al., 2017; Hochstrasser and Hilbi, 2022), it does not capture the full complexity of water environments. Growth metrics cannot directly predict prevalence and occurrence of *Legionella* in water systems, where nutrient availability, microbial interactions, hydraulic flow, plumbing materials, stagnation, and other abiotic conditions act jointly (Hammes et al., 2025). Beyond temperature, identified as a dominant predictor of *Legionella* growth rates in a recent meta-analysis, microbial interactions may also shape strongly co-occurrence and dominance patterns (Ortiz et al., 2026). For example, Cavallaro and colleagues (2023) found that different *Legionella* variants in shower hose biofilms showed distinct associations with bacterial and eukaryotic community members, thus suggesting separate ecological niches. Host availability may further influence these patterns, as *L. pneumophila* amplification depends on both temperature and amoebal host species (Buse and Ashbolt, 2011). Examining how temperature affects intracellular replication across different host-*Legionella* combinations is therefore essential to identify conditions supporting optimal growth.

Strain-level variability in growth metrics also calls for more dedicated experiments with clinically important and environmentally prevalent *Legionella* lineages, and especially *L. pneumophila*. For example, *L. pneumophila* sg 1 sequence-type (ST) 1905 persisted in geographically dispersed environments in Portugal many years after a large Legionnaires’ disease outbreak in 2014, thus indicating long-term environmental persistence of an outbreak-associated lineage (Manageiro et al., 2024). In Switzerland, a case-control study further demonstrated that clinical isolates were dominated by specific *L. pneumophila* lineages, with ST 23 being the most frequently ST isolated from clinical samples, also suggesting broad and extended environmental persistence (Bigler et al., 2026). Therefore, linking controlled laboratory studies with environmental observations is critical to assess whether growth metrics contribute to the environmental persistence and dominance of clinically relevant lineages.

### Practical relevance for *Legionella* control and monitoring in building water systems

#### Temperature control can be effective but locally imperfect

Temperature management is one of the main strategies used to control *Legionella* spp. in building plumbing systems, with guidance generally recommending cold water kept below 25°C, ideally even below 20°C, and recirculating hot water and boilers kept above 55°C and 60°C, respectively (NASEM, 2020). The cold water limit should be interpreted as a risk-reduction target rather than a biological threshold below which growth is prevented. For hot water, large-scale studies support this protective effect while showing that thermal control is not absolute. In a meta-analysis of hot water systems in large hotels, temperatures over 55°C reduced the odds of detecting *Legionella* spp. by 83%, while 59°C was associated with only an 8% probability of detection (Rasheduzzaman et al., 2020). Similarly, a dataset of nearly 300,000 measurements from public and residential buildings identified temperature thresholds of 56°C in the hot water supply and 53°C for return flows, below which *Legionella* spp. occurrence increased by factors of 18.7 and 7.5, respectively (Kistemann et al., 2024). Although these field-scale threshold temperatures are higher than the temperatures at which growth was observed for most *Legionella* species in our study (> 50°C), they do not necessarily imply greater thermotolerance among strains prevalent in the built environment. Temperatures in building plumbing systems are in reality spatially and temporally heterogenous. Heat losses, distal stagnation, dead legs, or cold water mixing can create microenvironments where water is at a more permissive temperature range (Hammes et al., 2025).

#### Climate warming may create opportunities for (re)growth

Climate warming is expected to increase the frequency, duration and intensity of heatwaves worldwide (Perkins-Kirkpatrick and Lewis, 2020), which may prolong periods when water systems remain within more permissive growth ranges for clinically relevant *Legionella* spp. (20 - 40°C). Groundwater temperatures are projected to rise globally by 2.1 - 3.5°C depending on the climate scenarios (Benz et al., 2024), while drinking water distribution systems are expected to warm as ambient air and soil temperatures increase (Lai and Dzombak, 2021). Urban heat island effects can further warm drinking water during distribution, with increases of up to 8°C reported in a city with a northern climate (Absalan et al., 2024). These temperature changes are large enough to alter growth opportunities for some *Legionella* species. In particular, the transition from no growth at 16°C to growth by more than half of the strains at 20°C suggests that even small increases in cold water temperature could open new permissive niches, provided other ecological and abiotic conditions favorable. Further warming could also alter growth advantages among species, as illustrated by *L. anisa*, which showed low µ_max_ < 25°C, but was among the species growing fastest at 30°C (**Fig. 3**A).

Moreover, climate mitigation efforts to reduce the carbon footprint associated with hot water production in building plumbing systems, such as lowering boiler setpoints, peak shaving, reduced hot water recirculation, or any other energy-efficiency technologies, may also reduce the thermal barrier provided by higher water temperatures (Roman et al., 2025). In our study, several strains shifted from maximal relative growth to no detectable growth within only 2 - 3°C above their optima (**Fig. 4**). Thus, even modest reductions in hot water temperatures, already offering energy benefits (Hadengue et al., 2022), could create temperature conditions supporting near-maximal *Legionella* growth. Finally, the duration of exposure to permissibe temperatures may also matter, given that warmer temperatures shortened the time required to initiate growth (**Fig. 3**B). Future work should therefore examine how the magnitude and duration of temperature fluctuations affect growth initiation, particularly when transient periods within permissive temperature ranges are sufficient to permit (re)growth.

#### Medium composition and incubation temperature can bias isolation and monitoring

The higher carrying capacities of all *L. pneumophila* strains likely reflect the optimization of conventional media (BCYE, BYE) toward this species, consistent with earlier evidence that conventional agar media favor *L. pneumophila* over several non-*pneumophila* species (Lee et al., 1993). Other than medium composition, recovery of *Legionella* spp. may also be influenced by incubation temperature, especially given the contrasting temperature optima observed in our study. For example, more *Legionella* spp. isolates were recovered by culture from groundwater sources with incubation at 30°C than at 35°C (Brooks et al., 2010). Similarly, Drasar et al. (2022) reported increased species detection in environmental samples, including many potential novel *Legionella* species, when these were initially incubated at 30°C. Together, medium composition and incubation temperature can select for certain *Legionella* species. Therefore, these results support incubation at temperatures closer to species- or strain-specific optima for targeted monitoring, and temperatures relevant to those from the source environment for isolation, with longer incubation periods possibly required where conditions delay growth.

## Conclusion

This study provide, to our knowledge, the largest comparative dataset of temperature-dependent growth of 18 *Legionella* strains, including 15 different species and four *L. pneumophila* strains, over a broad temperature range relevant to building plumbing systems (16 - 50°C). Together, these results highlight several implications for modelling *Legionella* ecology and temperature-related dominance patterns and improving monitoring and control strategies, including the need to consider *Legionella* diversity:

- Different *Legionella* strains showed distinct thermal profiles, with marked variability in growth ranges, optima, growth metrics, and thermal sensitivities across 16 - 50 °C.
- Temperature affected how fast strains grew and how quickly they started growing, with most strains reaching their highest µ_max_ at 35 - 40°C, and generally delayed or reduced growth at low (< 25°C) and higher (> 40°C) thermal extremes.
- Most *Legionella* strains grew strictly between 20 and 40°C, but *L. londiniensis* and two *L. pneumophila* strains strikingly retained growth at 48 - 50°C.
- Small temperature differences, even as little as 2 - 3°C, can determine whether some *Legionella* strains grow or retain high relative growth near their temperature optimum or lower and upper growth boundaries.
- Thermal sensitivity ranged from 3 to 7 %/°C, with *L. pneumophila* sg 6 among the least sensitive strains and *L. anisa* the most sensitive.
- *L. pneumophila* strains generally had significantly higher carrying capacities than non-*pneumophila* species, indicating that conventional culture media (BCYE, BYE) may favor this species.

## Materials and Methods

### *Legionella* strains and growth media

A total of 18 clinically relevant *Legionella* strains were used in this study. Species that were obtained from the National *Legionella* Reference Center (Bellinzona, Switzerland) (clinical isolates) included *L. londiniensis*, *L. anisa*, *L. feeleii*, *L. bozemanii*, *L. jordanis*, *L. longbeachae*, two *L. pneumophila* sg 1 annotated I and II, *L. pneumophila* sg 6, and *L. pneumophila* sg 8. The other strains were obtained from the Deutsche Sammlung von Mikroorganismen und Zellkulturen collection (DSMZ, Germany) (reference strains) and included *L. micdadei* (DSM16640), *L. rubrilucens* (DSM11884), *L. gormanii* (DSM16641), *L. maceachernii* (DSM16642), *L. dumoffii* (DSM17625), *L. erythra* (DSM17644), *L. wadsworthii* (DSM21896), and *L. taurinensis* (DSM21897).

Buffered charcoal yeast extract (BCYE) supplemented with L-cysteine (no. PO5072A, Thermo Fisher Scientific) was used for the revival of cryopreserved *Legionella* stocks stored at –80°C (20% glycerol [v/v]), subsequent colony isolation, and inoculation of broth cultures. Buffered yeast extract (BYE) broth was used as the liquid growth medium (pH: 6.85 - 6.95) and consisted of 10 g/L yeast extract, 1 g/L α-ketoglutaric acid, 10 g/L ACES buffer, 0.4 g/L L-cysteine monohydrochloride, and 0.25 g/L ferric pyrophosphate, with the latter two compounds dissolved in 10 mL sterile water prior to addition. The final medium was vacuum filtered with 0.2 µm (47 mm) polycarbonate membranes and stored at 4°C.

### Microplate preparation for plate reader measurements

Cryopreserved strains were revived on BCYE agar at either 37°C for 4 days or 30°C for 5 - 6 days in a humidity incubator (85% relative humidity). These two cultivation temperatures (30 and 37°C) were included to assess whether thermal history influenced subsequent growth dynamics. Single colonies were then transferred into 14 mL polypropylene culture tubes containing 3 mL BYE and incubated at the same temperature (30 or 37°° C) for 3 days with orbital shaking (180 - 220 rpm) until late-stationary phase. Pure liquid cultures were then subjected to two consecutive centrifugation-washing cycles, each involving centrifugation at 2’500 x g for five minutes at room temperature (Hettich Rotina 380, Switzerland) followed by resuspension in sterile phosphate-buffered saline solution (PBS). After the second cycle, cells were resuspended in PBS to an OD_600_ of 0.1 (Biochrom Libra S4, UK).

96-well Nunc™ Edge™ plates (no. 267427, Thermo Fisher Scientific) were prepared by dispensing 180 µL BYE per well inoculated with 20 µL of the *Legionella*-PBS cell suspension to obtain a starting OD_600_ of 0.01. For temperatures above 40°C, the total volume in sample wells was increased to 250 µL (225 µL BYE and 25 µL *Legionella*-PBS) to compensate for evaporation. Triplicate wells were used for each *Legionella* strain, as well as for PBS and BYE controls. To minimize evaporation, peripheral wells were filled with 250 µL sterile water, and peripheral moats were filled with 2.5 mL sterile water.

### Temperature-dependent batch growth assays

Growth kinetics were obtained from a BioTek Synergy H1 microplate reader (Agilent, USA). Within the operational temperature range of the instrument, 96-well plates were incubated at 23 (i.e., room temperature, incubator off), 25, 30, 35, 37, 40, 43, and 45°C under continuous linear shaking at 567 cpm in the plate reader. For growth below standard room temperature, the plate reader was placed in a climate-controlled room set at 12 or 15°C, resulting in internal instrument temperatures of approximatively 16 and 20°C, respectively. OD_600_ measurements were recorded every 10 min for 5 days at 25 - 45°C and every 15 min for up to 7 days at 23°C and below.

For temperatures above the plate reader incubation limit of 45°C, assays were performed in 12-well plates (CELLSTAR®, Greiner Bio-One) with only the three *Legionella* strains exhibiting growth in previous assays at 45°C, namely *L. londiniensis*, *L. pneumophila* sg 6 and *L. pneumophila* sg 1 (I). Each well contained 1’800 µL of BYE inoculated with 200 µL of *Legionella*-PBS suspension (starting OD_600_ of 0.01) in six replicates, with inocula prepared as described in section 2.2. from liquid cultures at 30 and 37°C. Plates were then incubated at 48 and 50°C with orbital shaking (140 rpm) for 5 days, and OD_600_ was monitored by periodically transferring plates every 4 - 12 h from their hot shaker incubators to the plate reader. Additionally, control 12-well plates were kept at 48 and 50°C and were therefore not subjected to transient temperature fluctuations during transfers to the plate reader. OD_600_ measurements were recorded for these control plates at the beginning and the end of the incubation period.

### Growth curves analysis and statistical methods

OD_600_ measurements over time were acquired using the BioTek Gen5 Microplate Reader and Imager Software version 3.11. All data processing, visualization, growth parameter estimation, and statistical analyses were performed in RStudio version 2025.09.1+401 using the packages *growthcurver*, *readxl*, *dplyr*, *ggplot2*, and *stringr*. OD_600_ measurements for each sample well were corrected by subtracting, at each time point, the mean OD_600_ of the BYE broth triplicate wells. Growth parameters were estimated by fitting a logistic growth model to OD_600_ time-series data with the R package *growthcurver* and included maximum specific growth rate (µ_max_), carrying capacity, doubling time and lag phase. Observed thermal sensitivity was assessed from relative specific growth values, calculated by normalizing µ_max_ to the highest value observed for each strain at each growth temperature, and defined as the linear regression slope (%/° C) between the lowest and highest (always 100%) relative growth values. Finally, differences among experimental conditions, including prior cultivation temperature (30 or 37°C), strains, growth temperatures, and growth metrics, were assessed using the Kruskal-Wallis test, with statistical significance defined at p ≤ 0.05.

## Acknowledgments

This work was supported by the Swiss National Science Foundation (SNSF) through Project Funding Grant number 10004937 to Frederik Albert Hammes. The SNSF did not participate in conducting the study, interpreting the results, or deciding to submit the manuscript, and the authors therefore declare no conflict of interest.

